# Biondi body amyloid inclusions affect levels of functional proteins in human choroid plexus epithelial cells: individual differences and likely effects on cerebrospinal fluid production

**DOI:** 10.64898/2026.12.09.772627

**Authors:** Brett A. Johnson, Aarij Gora, Ryan Salehi, Ashley A. Nguyen, Todd J. Soo, Michelle I. Kim, Tejas Thirumalai, Riley E. Scanlon, Caren Yassa, Michael J. Neel, Edwin S. Monuki

## Abstract

Biondi body amyloid inclusions accumulate in human choroid plexus epithelial cells during middle age, potentially threatening central nervous system homeostasis. To determine if Biondi bodies are associated with changed levels of proteins important to choroid plexus function, we selected postmortem sections from twelve donors partially affected by Biondi bodies, and we compared immunostaining for six proteins in epithelial cells with and without the amyloid inclusions. Biondi bodies were associated with significant decreases in staining for carbonic anhydrase 2 and the sodium potassium chloride cotransporter NKCC1, as well as with increases for aquaporin 1, suggesting possible Biondi body-associated impairment of cerebrospinal fluid production. In addition, increases in punctate cytosolic staining for the tight junction protein claudin 5 suggested potential decreases in barrier function. Choroid plexus specimens differed in their degrees of change, with individual donors also showing BB-associated differences in staining for anion exchange protein 2 and transthyretin. We further noted instances of unexpected variability in localization and staining intensity within and across specimens independently of Biondi bodies. Our results indicate the likely pathological nature of Biondi bodies, and they further our understanding of age-related changes to the choroid plexus that may predispose the brain to neurodegenerative disease.

## Introduction

Through their production and conditioning of the cerebrospinal fluid (CSF), choroid plexus (ChP) epithelial cells (CPECs) provide important homeostatic support for the brain and spinal cord, as well as forming the blood-CSF barrier (Lehtinen et al., 2013; Lun et al., 2015; Spector et al., 2105; Ghersi-Egea et al., 2018). Age-related changes to human CPECs could result in altered CSF composition, reduced CSF production, and/or impaired blood-CSF barrier integrity (May et al., 1990; Preston, 2001), thereby putting the CNS at risk for neurodegenerative disease. However, there has been little or no data on whether any individual age-related change to CPECs is pathological (i.e., whether it impairs CPEC function).

The accumulation of intracellular Biondi body (BB) amyloid inclusions is perhaps the best-studied and most intriguing age-related change to CPECs (Biondi, 1933; Miklossy et al., 1998; Wen et al., 1999; Ghetti et al. 2024, Neel et al. 2026a,b). Biondi bodies increase in abundance abruptly in midlife (around 50-65 years) and affect the majority of CPECs in most people over seventy (Wen et al., 1999; Cottrell et al., 2001; Neel et al., 2026a), continuing to increase exponentially in size and/or number throughout later life (Neel et al., 2026a). Their spatially clustered distribution suggests a prion-like spread within the ChP (Neel et al., 2026a).

BBs exhibit distinct, stereotyped morphologies that can differ in relative proportions across individuals (Neel et al., 2026b). The structures typically include an autofluorescent, lipofuscin-like core that can be stained by using lipophilic dyes or antibodies to lysosomal proteins (Biondi, 1933; Ghetti et al., 2024; Neel et al., 2026b), as well as amyloid fibrils forming halos, rings, and/or prong-like extensions that can be stained by using thioflavin S (ThS), periodic acid Schiff’s stain, Congo red, or silver stains (Biondi, 1933; Shuangshoti & Netsky, 1970; Eriksson & Westermark, 1990; Miklossy et al., 1998; Wen et al., 1999; Neel et al 2026b). Amyloid fibrils prepared from the ChP have been identified as aggregates of TMEM106B (Ghetti et al., 2024), a trans-membrane lysosomal protein that forms amyloid throughout the aging brain, both in the presence and absence of neurodegenerative disease (Perneel et al., 2023). Antibodies to the C-terminal region of TMEM106B label structures indistinguishable from BBs in the ChP (Perneel et al., 2023), and anti-TMEM106B immunofluorescence surrounding the lipofuscin-like cores of BBs can colocalize with the tau amyloid-preferring dye, pFTAA (Ghetti et al., 2024).

BBs can stretch or pierce CPEC membranes (Miklossy et al., 1998; Kiktenko,1986), and amyloid aggregates in other cell types can sequester proteins involved in nuclear transport and stress responses, thereby impairing critical cellular processes (Olzscha et al., 2011; Woerner et al, 2016; Chou et al., 2018; Mookherjee et al., 2019), but more direct evidence indicating an effect of BBs on CPEC function is lacking. As a step in determining whether BBs might impact CPEC function, we stained sections of postmortem human ChP using ThS to label BBs together with antibodies against various proteins subserving important CPEC functions to assess the potential impact of BBs on levels of these proteins.

The antigens we investigated included proteins involved in regulating or effectuating water pumping (anion exchange protein 2, carbonic anhydrase 2, NKCC1, and aquaporin 1), the secretory protein transthyretin, and the tight junction protein claudin 5. Anion exchange protein 2 (AE2, encoded by the SLC4A2 gene) exchanges chloride and bicarbonate ions, and it is strongly expressed along the basolateral membrane of CPECs (Lindsey et al., 1990). Carbonic anhydrase 2 (CA2) catalyzes the interconversion between bicarbonate and protons ↔ water and CO_2_, and it regulates intracellular pH and ion concentrations; when its activity is inhibited, CPECs fail to pump water, the main component of CSF (Vogh, 1980; Barbuskaite et al., 2022). NKCC1 is a Na–K–Cl cotransporter (encoded by the SLC12A2 gene) located along the apical CPEC membrane, and it is likely to be the primary CPEC water pump responsible for producing CSF (MacAulay & Toft-Bertelsen, 2023). Aquaporin 1 (AQP1) is a passive water channel located primarily apically in CPECs that likely also contributes to partitioning water between intracellular and extracellular compartments (Nielsen et al., 1993; Speake et al., 2003). The secretory protein transthyretin (TTR), a transporter of thyroid hormone into the CSF, is a main transcript of CPECs (Janssen et al., 2013; Lun et al., 2015), and it can also bind and cleave the amyloid beta peptide (Scharzmann et al., 1994; Costa et al., 2008; Li et al., 2013), conferring protection against neuropathology and cognitive decline in mouse models of Alzheimer’s disease (Choi et al., 2007, Buxbaum et al., 2008, Silva et al., 2017). Claudin 5 (CLDN5) is one of several CPEC tight junction proteins (Lippoldt et al., 2000), and its transcription in the ChP is reduced in Alzheimer’s disease, frontotemporal dementia, and Huntington’s disease (Bergen et al., 2015; Kant et al., 2018; Stopa et al., 2018).

We find that BBs can have significant effects on the levels of CPEC functional proteins as judged by the intensity of immunostaining, including changes likely to be pathological and related to reduced CSF production. Because BB formation precedes the development of numerous neuropathological changes (Neel et al., 2026a), impaired expression of important CPEC proteins may put the brain at risk for neurodegenerative disease. However, the patterns of affected expression differed considerably among different postmortem cases. The subcellular distributions of some of the proteins were also apparently aberrant in some of the cases, highlighting further the emerging theme of individual variation in the status of CPECs in postmortem tissue.

## Methods

### Tissue

Specimens of ChP (glomus) were taken from the atrium (trigone) of the lateral ventricle during cutting of fixed brains by either the UCI Alzheimer’s Disease Research Center (ADRC) or the UCI Medical Center (MC) autopsy service. In addition to differences in postmortem intervals (Table 1, ADRC < MC), the autopsy service fixed brains in formalin, whereas the ADRC used freshly prepared 4% paraformaldehyde. For all cases, tissue specimens were embedded in paraffin and sectioned at 5-µm thickness.

**Table 1.** Cases in this study.

| donor | ID#<sup>1</sup> | age | sex | pmi<sup>2</sup> (h) | BB %<sup>3</sup> | condition |
|---|---|---|---|---|---|---|
| 1<sup>4</sup> | 657534 | 61 | F | 6.8 | 58.2 | Trisomy 21, Alzheimer’s disease |
| 2<sup>4</sup> | 429271 | 55 | F | n.a.<sup>5</sup> | 33.7 | Trisomy 21, Alzheimer’s disease, cerebrovascular disease |
| 3<sup>6</sup> | 185324 | 58 | M | 46 | 14.9 | Obesity, bipolar, ulcer |
| 4<sup>6</sup> | 368988 | 43 | M | 36 | 54.7 | Diabetic ketoacidosis, alcohol abuse, macrovesicular steatosis, cirrhosis |
| 5<sup>6</sup> | 499605 | 51 | M | 255 | 25.2 | Congestive heart failure, subacute spinal epidural abscess |
| 6<sup>6</sup> | 318413 | 46 | F | n.a. | 28.2 | Systemic lupus erythematosus, sepsis, nephrectomy with recurrent urinary tract infections, brain death, neuromyelitis optica spectrum, acute toxic encephalopathy, transtentorial herniation, hemorrhage, autoimmune encephalitis, seizure disorder |
| 7<sup>6</sup> | 319732 | 55 | M | 113 | 24.3 | Congestive heart failure, diabetes mellitus type 2, striatal infarct (small, old) |
| 8<sup>6</sup> | 647308 | 49 | M | 42 | 50.4 | Miliary tuberculosis, meningitis (treated), subdural hematoma, intracerebral hemorrhage |
| 9<sup>4</sup> | 335909 | 85 | F | 6.0 | 25.7 | APOE 2/2, hypertension, hyperlipidemia, diabetes mellitus type 2 |
| 10<sup>6</sup> | 293088 | 65 | M | 126 | 34.1 | Aortic dissection, pericardial tamponade |
| 11<sup>6</sup> | 363485 | 16 | M | 167 | 36.5 | Diabetic ketoacidosis (HbA1c 14.0), undiagnosed diabetes mellitus type 1,attention deficit hyperactivity disorder, asthma, hepatomegaly, cardiomegaly with accelerated atherosclerosis |
| 12<sup>6</sup> | 321131 | 56 | F | n.a. | 19.6 | Remote cervical cancer, hyperthyroidism, subarachnoid hemorrhage, encephalomalacia |

<sup>1</sup> Identification number to allow tracking of cases across our publications.
<sup>2</sup> pmi, postmortem interval
<sup>3</sup> Percent of CPECs with BBs (manual determination; Neel et al., 2026a).
<sup>4</sup> Donor from the UCI ADRC
<sup>5</sup> n.a., not available
<sup>6</sup> Donor from the UCI Medical Center autopsy service

### Immunostaining

Immunostaining for CPEC functional proteins involved deparaffinizing sections (xylenes followed by a descending series of ethanol concentrations to 50%) and incubating in 0.5% ThS (T1892-25G, Millipore-Sigma) in 50% ethanol, followed by washes in 50% ethanol and then Tris-buffered saline (TBS). Antigen retrieval was then performed in 10 mM sodium citrate, pH6 in a vegetable steamer for 20 minutes, followed by blocking in 5% donkey serum and 0.3% Triton X-100 in TBS and overnight incubation at 4°C with individual primary antibodies diluted in 1% donkey serum and 0.3% Triton X-100 in TBS.

Primary antibodies included rabbit anti-CA2 (1:500 ThermoFisher PA5-78897), rabbit anti-NKCC1 (1:100 Proteintech 13884-1-AP), rabbit anti-AQP1 (1:1000 Millipore AB2219), mouse anti-AE2 (1:100 Santa Cruz Biotech SC376632), sheep anti-TTR (1:3000 Abcam AB9015), and rabbit anti-CLDN5 (1:100 Invitrogen 34-1600). Primary antibodies were detected using 1:200 Alexa 647-donkey secondary antibodies from ThermoFisher (anti-rabbit: A-31573, anti-mouse: A-31571, anti-sheep: A-21448) for 1 hour at room temperature in the same vehicle used for the primary antibodies followed by counterstaining with Hoechst 33342 (Invitrogen) and coverslipping with Fluoromont G (Southern Biotech).

### Image analysis

Quantitative assessment of the intensity of immunostaining involved capturing twenty different images across a single section of each case using a Keyence BZ-X810 microscope, a monochromatic photodetector, a 40X objective, and filter sets for DAPI (Hoechst signal), GFP (ThS signal), and Cy5 (Alexa 647 signal). Fields were chosen by viewing the GFP while blind to the Cy5 channel. Criteria for capturing an image included the presence of both BB-positive and negative CPECs (targeting at least 50 total) as well as the quality of the section. After selecting a field, the objective was focused on the Cy5 channel, and the exposure time was set to be just at or below the level resulting in saturating the CPEC signal anywhere in the field. Saved images (.tif format) were then stacked and cropped in ImageJ (FIJI) to contain a balance of BB-positive and negative CPECs (targeting about 50 total).

Images of stained proteins exhibiting signal across the CPEC cytoplasm (CA2, TTR, and CLDN5) were analyzed using QuPath (see Fig.1, left). While viewing the DAPI and Cy5 channels only, all CPECs in the cropped image were outlined using the polygon tool. After all fields were annotated in this manner, the CPECs were viewed using only the DAPI and GFP channels and classified for whether or not they possessed any BB (Neel et al., 2026a). Measurements of average intensity were exported.

**Figure 1.**
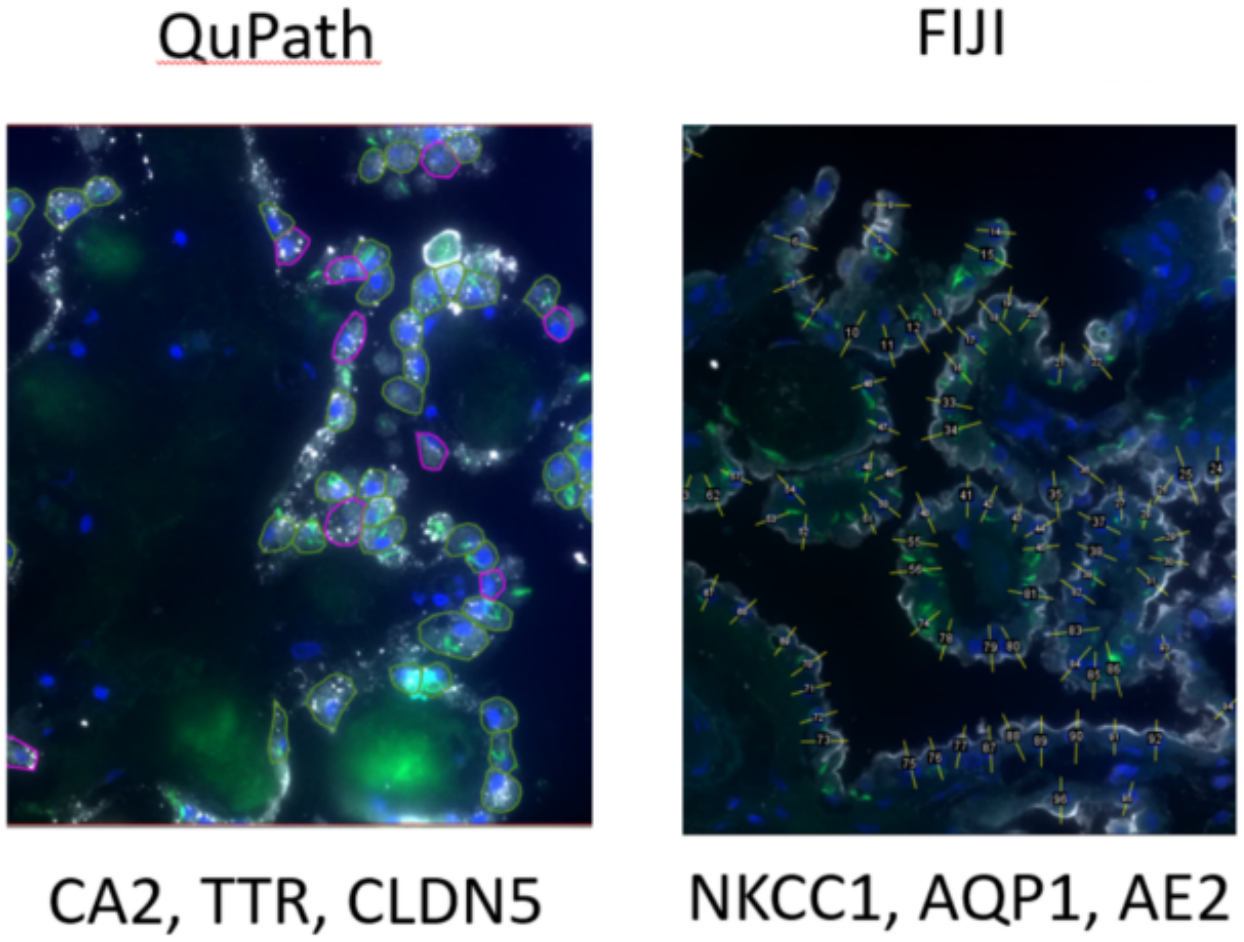
Analysis of immunofluorescent staining of CPEC functional proteins. **Left**: proteins appearing across the CPEC cell body were analyzed by outlining images of cells using QuPath while displaying only the Hoechst (blue) and immunostaining (gray) channels. CPECs were later classified as containing (olive outlines) or lacking (maroon outlines) BBs while viewing only the Hoechst and ThS (green) channels, followed by reporting mean fluorescent intensity across the immunostaining channel. **Right**: proteins present on a CPEC membrane (apical: NKCC1 and AQP1, basal: AE2) were analyzed by drawing a line segment orthogonally across the appropriate membrane using FIJI (ImageJ) while viewing only the Hoechst (blue) and immunostaining (gray) channels. Saved line segment ROIs were applied to only the immunostaining channel, profiles were plotted, and gray values representing the location of the membrane were obtained. Cells were later classified for the presence of BBs while applying the saved line segments while viewing the Hoechst and ThS (green) channels.

Images of stained proteins normally found at the apical CPEC membrane (NKCC1 and AQP1) or the basal membrane (AE2) were analyzed using FIJI (see Fig.1, right). While viewing the DAPI and Cy5 channels only, a profile orthogonal to the monolayer was drawn across all CPECs in the cropped image, and the positions of the line segments were saved in an ROI set. While viewing only the Cy5 channel, the profile was plotted and the value of fluorescence intensity at the location estimated to best represent the appropriate membrane was exported for each CPEC. CPECs were then viewed using only the DAPI and GFP channels, the appropriate ROI set was applied and each CPEC was classified for whether or not it possessed any BB. Statistical analysis of staining intensities was performed using GraphPad Prism10 or 11 software.

## Results

### Quantitative analysis revealed effects of BBs on CPEC functional proteins

We selected twelve tissue donor cases partially affected by BB amyloid accumulation (Table 1) and stained 5-micron FFPE sections using ThS and antibodies to one of six functional proteins including several involved in water pumping (CA2, NKCC1, AQP1, and AE2), the secretory protein TTR, and the tight junction protein CLDN5 (72 total combinations of donor and antigen). We imaged fields that contained a mixture of affected and unaffected CPECs, and then we analyzed the intensity of immunostaining associated with each CPEC while blind to the ThS/BB channel. For proteins yielding a cytoplasmic distribution, CPECs were outlined for this analysis, and results were obtained as average intensity. For proteins localized to membranes, orthogonal profiles across the appropriate membrane were generated for each CPEC, and results were obtained as intensities at the membrane (Fig. 1). Differences in intensities between cells with and without BBs were then analyzed using a 2-tailed Mann-Whitney U, nonparametric statistic (Table 2). (Due to the number of comparisons involved in this study, the meaning of p < 0.05 for any individual comparison is unclear as 3-4 would be expected to arise by chance alone. Despite being shown in Table 2, comparisons with p > 0.01 will be ignored in the following descriptions.) Violin plots showing every data point and reflecting relative degrees of change are shown in Fig. 2.

**Figure 2.**
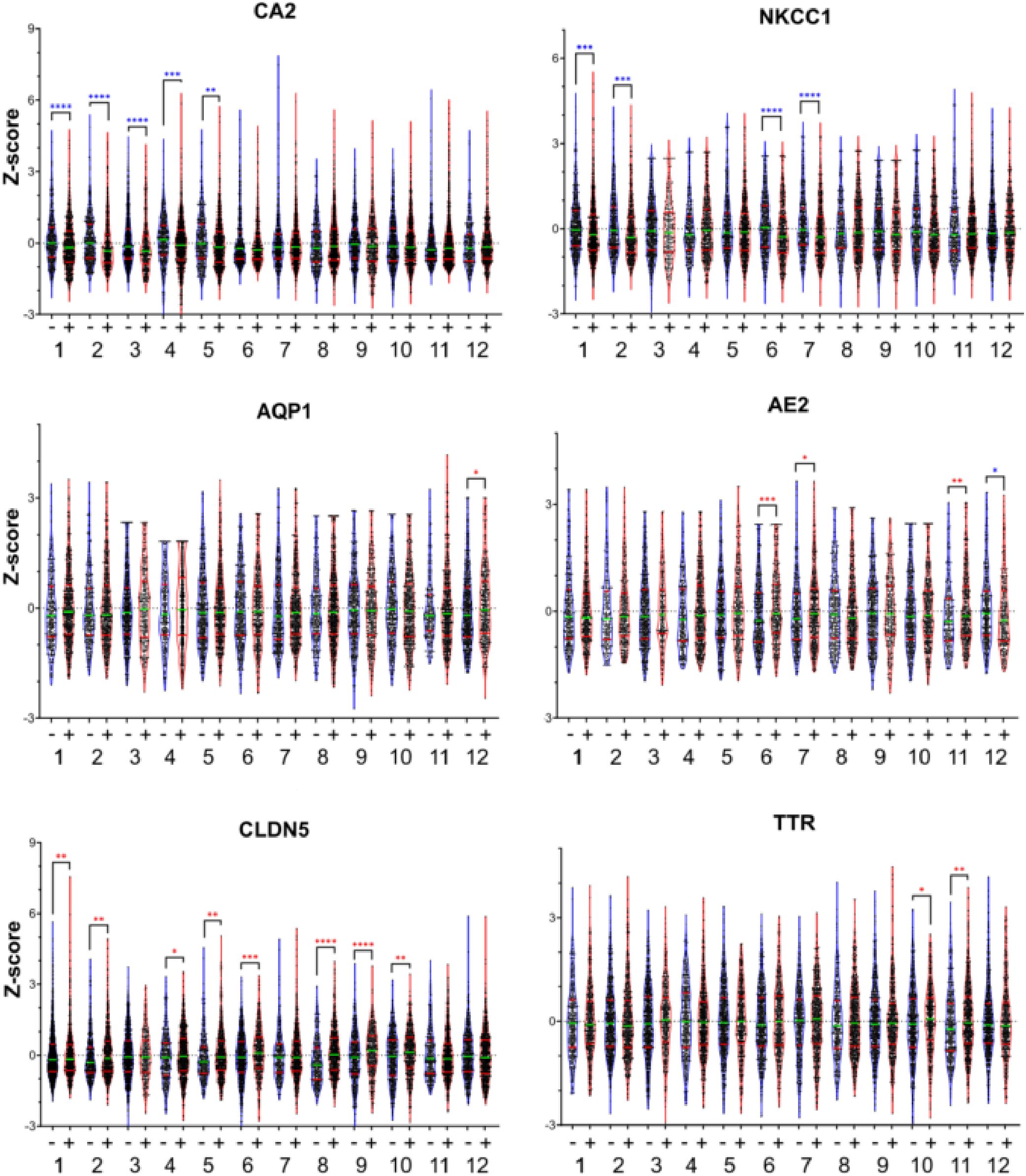
Violin plots showing the distribution of staining intensity values from each CPEC for each protein in sections from each donor (#1-12), separately for cells with (+) and without (-) Biondi bodies. **Asterisks** represent significant differences (blue = decreases, red = increases) in Mann-Whitney U tests for each section (****, p < 0.0001; ***, p < 0.001; **, p < 0.01; *, p < 0.05). Values are given as z-scores relative to the mean and standard deviations of values across each individual section (positive and negative CPECs combined). Note the larger spread of z-scores for CA2, NKCC1, and CLDN5. **Green lines** indicate medians. **Horizontal red lines** indicate the quartile ranges.

**Table 2.** Effect of BBs on CPEC functional proteins.

|  | Water pumping/ionic balance |  |  |  | Barrier | Secretion |
| donor | CA2 | NKCC1 | AQP1 | AE2 | CLDN5 | TTR |
|---|---|---|---|---|---|---|
| 1 | ↓↓****<sup>1</sup> | ↓↓*** | ns | ns | ↑↑** | ns |
| 2 | ↓↓↓***<sup>1</sup> | ↓↓↓***<sup>1</sup> | ns | ns | ↑↑** | ns |
| 3 | ↓↓↓****<sup>1</sup> | ns | ns | ns | ns | ns |
| 4 | ↓↓***<sup>1</sup> | ns | ns | ns | ↑* | ns |
| 5 | ↓↓** | ns | ns | ns | ↑↑** | ns |
| 6 | ns | ↓↓↓****<sup>1</sup> | ns | ↑↑↑***<sup>1</sup> | ↑***<sup>1</sup> | ns |
| 7 | ns | ↓↓****<sup>1</sup> | ns | ↑↑* | ns | ns |
| 8 | ns | ns | ns | ns | ↑↑↑****<sup>1</sup> | ns |
| 9 | ns | ns | ns | ns | ↑↑****<sup>1</sup> | ns |
| 10 | ns | ns | ns | ns | ↑** | ↑* |
| 11 | ns | ns | ns | ↑↑** | ns | ↑↑***<sup>1</sup> |
| 12 | ns | ns | ↑↑* | ↓↓* | ns | ns |

↓, Decrease in CPECs with BBs; ↑, increase
↑↑↑, > 10% Change; ↑↑, > 5% change; ↑, < 5% change
\*\*\*\*, p < 0.0001; \*\*\*, p < 0.001; \*\*, p < 0.01; \*, p < 0.05; ns, not significant (individual Mann-Whitney U tests, 2-tailed)
<sup>1</sup> Experiment-wise p < 0.05 following Bonferroni adjustment

Quantitative analysis revealed significant differences for most individual tissue donors in the study (Table 2). BBs were associated with significant reductions in staining intensity for two proteins critical for CPEC water pumping, CA2 and NKCC1, in donors 1 and 2. Donors 3 through 5 also showed significantly reduced CA2 staining in CPECs with BBs, but without significant changes in NKCC1 staining, whereas donors 6 and 7 showed robust decreases in NKCC1 staining without significant changes in CA2. When the degrees of change were evaluated across all 12 donors (Fig. 3), CA2 staining was found to be significantly decreased in CPECs with BBs, while BB-associated decreases in NKCC1 just missed significance at the p < 0.05 threshold.

**Figure 3.**
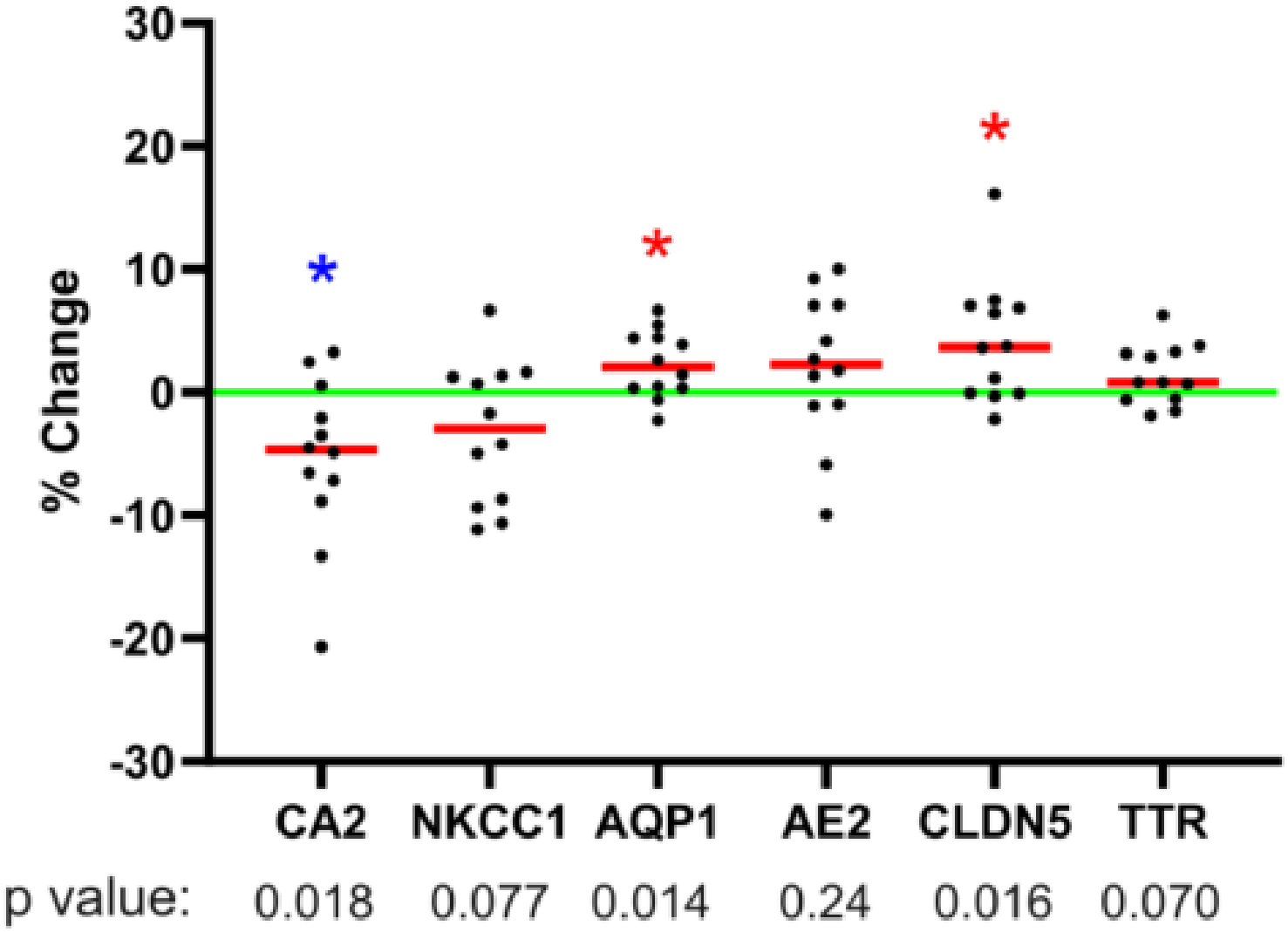
BB-associated differences in fluorescent staining intensity across different tissue donors, expressed as a percentage of the values for the unaffected CPECs. **Red lines** indicate the means. Two-tailed, one-sample t-tests were used to assess statistical significance against the null hypothesis of no difference between affected and unaffected cells.

Immunostaining for AQP1, a passive water channel primarily expressed on the apical membrane of CPECs, was significantly elevated in CPECs containing BBs when differences in median levels of staining were analyzed across the 12 donors (Fig. 3), yet only donor 12 showed a moderate increase associated with an uncorrected p value of <0.05. On the other hand, staining for AE2, the anion exchange protein responsible for bicarbonate transport on the basal aspect of CPECs and therefore relevant to ionic balance and water pumping, was not significantly altered when analyzed across the 12 donor cases, but showed evidence of increases in individual donors 6, 7, and 11.

Staining for the tight junction protein CLDN5 was significantly elevated in BB-containing CPECs across the 12 cases (Fig. 3), as well as in numerous individual donors, including robust increases in donors 8 and 9, for which changes in the staining for other proteins did not show significant differences.

Donor #11, a unique case involving early BB accumulation in a diabetic teenager (Neel et al., 2026a), was also unique in showing a robust BB-associated increase in staining intensity for the CPEC secretory protein TTR. A nearly significant, but small, BB-associated increase in TTR staining intensity was also observed across the 12 donors (Fig. 3).

### Unexpected localization of CPEC functional proteins and variation in staining intensity independent of BBs

During these studies, we also encountered examples of immunostaining that highlighted variations in subcellular localization and staining intensity across different cases as well as across different CPECs within a given case, apparently independent of the presence of BBs.

Although CA2 is considered to be a cytoplasmic enzyme (Kumar et al., 2021), many of the specimens we studied showed a punctate staining pattern over the cell body (Fig. 4a,b), and most cases included CPECs showing a concentration of immunoreactivity along the apical membrane (Fig. 4c). The CA2 staining intensity varied greatly across different CPECs in the same 5-micron section, independently of any association with BBs (Fig. 4a-c).

**Figure 4.**
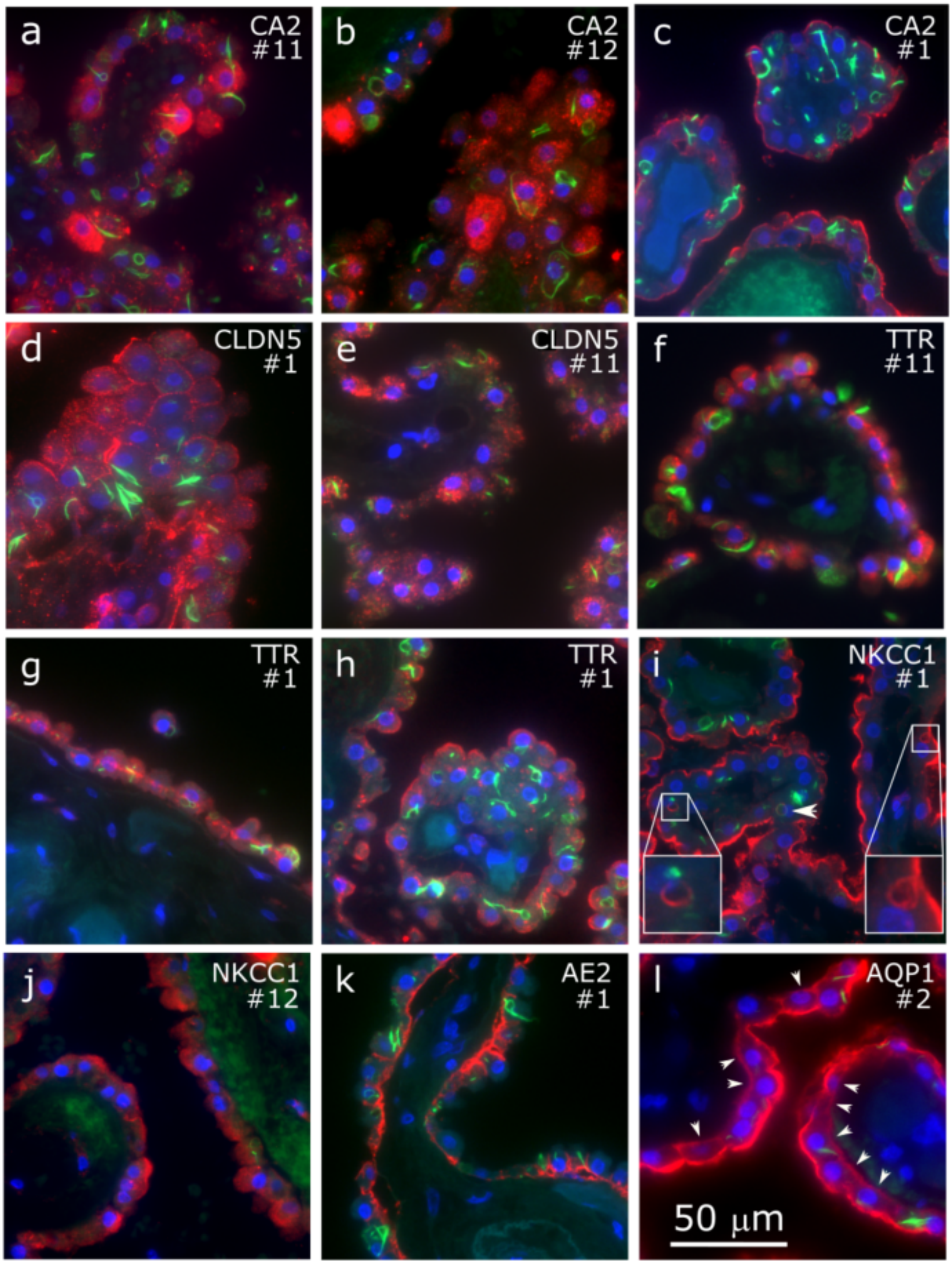
Examples of immunostaining, including unexpected staining patterns and BB-independent variations in staining intensity across CPECs. Blue staining is Hoechst, green is ThS, and red is immunostaining. Proteins and tissue donors are identified in the **upper right corner** of each panel. **Insets** in **panel i** highlight labeling of vacuoles by antibodies to NKCC1; the **arrowhead** indicates co-localization of NKCC1 and ThS (amyloid) staining. **Arrowheads** in **panel l** represent basal membrane staining by antibodies to AQP1.

CLDN5 was rarely located along the lateral CPEC membranes in a manner consistent with what might be expected for a tight junction protein (Fig.4d). Instead, immunostaining usually appeared throughout the cytoplasm, often in a punctate pattern (Fig.4e). Cytoplasmic localization of CLDN5 immunoreactivity was observed for all additional cases we have stained outside of this study, including perinatal and teenage tissue donors (not shown), suggesting that the phenomenon is not inherently related to aging. Due to the localization of CLDN5 throughout the cytoplasm, we quantified immunostaining of this antigen by outlining CPECs.

In all specimens, TTR exhibited the punctate staining throughout the cytoplasm that is expected for a protein present in secretory granules. In several cases, TTR immunoreactivity was further concentrated in a band midway between the apical and basal borders of some CPECs (Fig. 4f,g). Apical concentrations of TTR immunoreactivity were also detected for clusters of CPECs in some specimens (Fig. 4h).

In addition to the apical membrane staining expected for antibodies to NKCC1, most specimens showed occasional staining around apparent vacuoles, possibly representing lipid droplets in CPECs (Fig. 4i). Some stained vacuoles were further encircled by ThS staining. Most specimens also exhibited punctate staining across CPEC cell bodies (Fig. 4j). AE2 displayed the expected basolateral distribution in all cases (Fig.4k), while AQP1 immunoreactivity was occasionally detected at the basolateral membrane in addition to its consistent localization along the apical membrane (Fig.4l).

## Discussion

We have obtained clear evidence that Biondi body amyloid inclusions are associated with altered immunostaining for proteins importantly involved in various CPEC functions, implying an effect on those functions. However, the effects varied greatly among different tissue donors and involved both decreases and increases in staining intensity.

### CSF production

Carbonic anhydrase 2, an enzymatic activity critical for CSF production (Vogh et al., 1980; Barbuskaite et al., 2022), and NKCC1, which is thought to be the primary water pump responsible for CSF production (MacAulay and Toft-Bertelsen, 2023), were both reduced in staining intensity in CPECs possessing BBs, although the effect was not evident in all tissue specimens. Given the aging-related increases in BB prevalence and load beginning in middle age (Wen et al., 1999; Cottrell et al., 2001; Neel et al., 2026a), BB-associated reductions in CA2 and/or NKCC1 levels could contribute to age-related decreases in CSF production. Measurements of CSF flow in humans are indirect and fraught with confounding variables (Preston, 2001). Nevertheless a number of studies have found indications of the hypothesized decreases either overall (May et al., 1990; Stoquart-Elsanki et al., 2007; Bailes et al., 2025) or in the lateral ventricle studied here (Vikner et al., 2024).

We detected BB-associated increases across tissue donors in the staining for aquaporin 1, a passive water channel found primarily on the CPEC apical surface. Given the inward osmotic gradient across the apical membrane, AQP1 would be predicted to result in flow of water from CSF into CPECs (MacAulay and Toft-Bertelsen, 2023), suggesting that increased levels of AQP1 may oppose CSF production by CPECs.

### Blood-CSF barrier

The appearance of blood plasma proteins in CSF in the absence of specific CPEC transport systems could be a sign of impaired blood-CSF barrier function, and the ratios of these proteins in CSF to plasma increases with age (Brettschneider et al, 2005; Castellazzi et al., 2020; Farinas et al., 2025). We found that immunostaining for claudin 5, a CPEC tight junction protein, was higher in CPECs containing BBs than in unaffected CPECs, both across and within individual tissue donors. On the surface, increases in tight junction proteins might be expected to increase barrier strength; however, CLDN5 was detected primarily as cytosolic punctae rather than laterally, as would be expected for a tight junction localization. Indeed, cytosolic aggregation of CLDN5 caused by an enterotoxin was associated with increased blood-brain barrier endothelial permeability (Lin et al., 2022).

### Individual variation in the effects of BBs

Although the immunostaining of every CPEC protein we studied showed evidence of being related to the presence of BBs overall or in some donors, the size and significance of the effects differed greatly between donors and proteins. The donors differed widely in age (16-85 years), postmortem interval (4-255 hours), sex, and underlying medical conditions. Individual donors can also differ in their relative proportions of distinct BB morphologies (Neel et al., 2026b). CPECs of one donor (#3), an obese individual, were found in a previous study to possess an unusually high abundance of large lipid droplets, likely related to adiposity (Espericueta et al., 2026). BBs in donor #4 displayed extreme spatial clustering, and donor #2, a 16-year old, untreated type 1 diabetic, was found to have a much higher prevalence of intracellular BB amyloid inclusions than would be predicted at his young age (Neel et al., 2026a). On the other hand, donor #9, an 85 year old with two alleles of apolipoprotein 2, a genotype that is protective against Alzheimer’s disease, was remarkable for a low prevalence of BBs for her age (Neel et al., 2026a). A much larger sample of cases with a higher throughput analysis will be needed to determine if any of these or other factors are indeed relevant to the different relationship between BBs and CPEC functional proteins.

### Anomalous localization of CPEC proteins

The aforementioned cytosolic punctae of CLDN5 staining were found in all specimens in this study regardless of differing donor ages and postmortem intervals, in CPECs with and without BBs, and in tissue specimens outside this study, including perinatal cases and cases with no concurrent metabolic disease. We therefore cannot yet offer an explanation for this phenomenon. Similarly, the occasional banding of TTR immunoreactivity in a location consistent with tight junctions or along the apical aspect of CPECs remains mysterious.

CA2 was often observed apically in CPECs in addition to its expected cytosolic location (Kumar et al., 2020). An apical localization of this enzyme is not entirely unprecedented. Apical concentration of CA2 in CPECs was evident in a previously reported aged case (Kida et al., 2002), and apical localization also has been reported for a pancreatic duct cell line (Alvarez et al., 2001). CA2 can associate with membrane-bound transporters to form “transport metabolons”, which may be relevant to the apical localization we have observed in CPECs (Becker & Deitmer, 2020).

### Immunostaining differences across CPECs independent of BBs

Different CPECs within individual donors varied in their staining intensity and subcellular localization, sometimes dramatically, which is illustrated for CA2 and CLDN5 in Fig. 4 and evidenced in the broad range of z-scores in Fig. 2. This phenomenon involved CPECs both with and without BBs. CA2 and CLDN5 are among the transcripts differentially expressed between CPEC subtypes 1a and 1b that emerge during ongoing differentiation of human stem cells into CPECs in culture, and these subtypes have been identified in postmortem human choroid plexus (Masters et al., 2025). Therefore, these subtypes might contribute to the variation in staining intensities we have observed here.

In addition to these developmental subtypes, functional or constitutional subpopulations of CPECs have been noted, including dark and light cells in electron micrographs (Dohrmann, 1970; Johanson et al, 1999), cells expressing specific ɣ-protocadherin proteins (Lobas et al., 2012), and transcriptomically derived subclusters of CPECs following single cell or nuclear RNA-sequencing of primary aged human choroid plexus (Yang et al., 2021; Groh et al., 2024). Furthermore, we have identified other aging-related changes that affect populations of CPECs, including accumulation of large lipid droplets (Espericueta et al., 2026) and oncocytic transformation (Yassa et al., 2026), the latter of which is also associated with changed staining intensities for CPEC proteins (Johnson et al., 2026). The interactions of multiple age-related changes to CPECs may therefore account for some of the cell-to-cell variations in protein staining intensity and subcellular localization we have observed.

### Magnitude of BB effects

Across donors, the mean differences (CPECs with versus without BBs) in the immunofluorescence staining intensity for the proteins we studied here were less than 5%, although they exceeded 20% for CA2 in donor #2. While a 5% change seems small, there are reasons to think that BBs have a larger impact on CPEC function than that value might portend.

First, the design of this study required that CPECs with and without BBs be present within the same choroid plexus specimen. BB prevalence rises rapidly, typically between 50 and 70 years of age, after which nearly every CPEC is affected and the amyloid load continues to increase (Wen et al., 1999; Neel et al., 2026a). Therefore, the partially affected choroid plexuses compatible with our design would be considered to be in a relatively early phase of BB accumulation, and the BB impact might be expected to increase with increasing prevalence and load.

Second, we used 5-micron tissue sections to classify CPECs as possessing or lacking BBs. Given that CPECs are 10-15 microns across (Murakami et al., 2025), there is a likelihood that some CPECs we classified as lacking BBs would have been seen to possess them in tissue above and/or below the plane of section.

## ACKNOWLEDGEMENTS

We are indebted to UCI neuropathologists for tissue collection and staff at the Experimental Tissue Resource in the UCI Pathology department for cutting sections. This work was partly funded through NIH awards P50AG016573 and P30AG066519 (ADRC) and R21MH109036 and R21AG064640 (ESM). We especially thank the donors and their families.

